# Bilateral analysis of the fascicular architecture of the human C7 nerve root: consistent rates but variable locations of reorganization

**DOI:** 10.64898/2026.12.01.770573

**Authors:** Florian J Jaklin, Laurenz Pflaum, Udo Maierhofer, Matthias Perik, Johanna Klepetko, Leopold Harnoncourt, Lukas Reissig, Oskar Aszmann

**Affiliations:** Clinical Laboratory for Bionic Extremity Reconstruction, Department of Plastic, Reconstructive and Aesthetic Surgery, Medical University of Vienna, Vienna, Austria; Department of Plastic, Reconstructive and Aesthetic Surgery, Medical University Innsbruck, Innsbruck, Austria; Division of Hand, Plastic and Aesthetic Surgery, LMU University Hospital, LMU Munich, Munich, Germany; Hand, Plastic- and Microsurgery, Burncenter BG Klinikum Unfallkrankenhaus Berlin and Chair of Hand, Replantation and Microsurgery Charité Universitätsmedizin, Berlin, Germany; Center for Anatomy and Cell Biology, Division of Anatomy, Medical University Vienna, Vienna, Austria; Department of Plastic, Reconstructive and Aesthetic Surgery, Medical University of Vienna, Vienna, Austria

**Keywords:** peripheral nerve, C7 nerve root, brachial plexus, micro-CT, fascicular architecture, intraneural topography, somatotopy

## Abstract

**Objective:** Peripheral-nerve interfaces and fascicle-selective surgery assume that nerves have an internal somatotopy. This study quantified how far the fascicular architecture of human cervical nerve roots persists along their course and how reproducible it is between an individual’s two sides.

**Approach:** Twenty-eight cervical nerve roots from 12 body donors were imaged by micro-CT at 11.3 µm isotropic voxel size: 17 C7 roots, including both sides in seven donors, and 11 roots from C5–C6 and C8–Th1. Fascicular trajectories were reconstructed as directed graphs. We measured the density of branching and merging events, the axial location at which separate fascicle groups first converged, and the retention between transverse planes of compartment topology (whether two groups lie in separate fascicles) and of spatial arrangement (their relative position).

**Main results:** Fascicles branched and merged continuously, at a median of 2.0 events per millimetre of root (one every 0.5 mm). In the seven bilateral donors, this rate agreed closely between sides (intraclass correlation coefficient [ICC] 0.95 for event density, 0.86 for a per-strand rate measure), whereas the axial location at which given fascicle groups converged did not (ICC −0.20). Between any two transverse planes, half of the initially separate fascicle pairs had merged within 3.8 mm. Spatial arrangement persisted longer: at 8 mm, 88 % of neighbour orderings were preserved, whereas only 25 % of pairs still occupied separate compartments. No difference was detected between cervical levels.

**Significance:** Root architecture is only partly reproducible within an individual. How often a root reorganizes is mirrored between the two sides, but where it does so is not. Fascicle groups merge within a few millimetres but largely keep their position relative to one another. In the proximal root, fascicle-level identity cannot be pre-specified from an atlas or the contralateral side and has to be identified in the individual root.

## Introduction

Clinical and translational work on peripheral nerves rests on the premise that a nerve is somatotopically organized, so that fibres to a given target occupy a broadly consistent topographical location that can be specified, spared, or targeted. This premise underlies fascicle-selective nerve transfer and grafting, and it is the design assumption behind implanted electrode interfaces that aim to stimulate or record from spatially defined fibre populations[1]. It is best documented distally, in the accessible major nerves, where serial cross-sections and MR neurography show fascicle groups holding consistent positions along much of their course[2,3], and where individual bundles can be traced within the trunk over "considerable distances"[4].

Proximally, between the spinal cord and the trunks of the brachial plexus, the picture is less clear. Since McKinley’s experiments on the animal sciatic nerve and Sunderland’s serial reconstructions of the human limb nerves, peripheral nerves have been described as an intraneural plexus in which fascicles repeatedly divide, unite, and re-divide, so that a fibre group occupying one compartment is progressively redistributed among its neighbours[5,6]. At the root, microdissection reports fibres bound for different targets to be mixed[7], and the last review of the field found no information on human fascicular anatomy at this level[3].

What is missing is a continuous three-dimensional account. Every description of intraneural plexus formation implies that a fascicular pattern identified at one level eventually ceases to describe the nerve at the next, but the distance over which this happens has not been determined for any human nerve. The closest published quantity is Sunderland’s longest constant-pattern run, which marks where change begins rather than how fast an identified relationship is lost[6]. Fascicular split and merge events have been counted along the human cervical vagus nerve from micro-CT[1], but the distance over which an identified fascicle group remains recognizable was not measured. The question is most pressing at the root, the level at which contralateral C7 transfer operates on an internal architecture whose gross separability has been measured[8] but whose reorganization along the root has not.

Here we describe the fascicular architecture of the proximal human cervical nerve root and ask three questions: how the root is organized, over what distance fascicle groups can be followed along it, and whether their arrangement is reproducible enough for a fascicular atlas to be constructed. To address them, we reconstructed the fascicular architecture from micro-CT as a directed graph, which allows fascicle groups to be tracked continuously in three dimensions rather than compared between sampled cross-sections. In seven donors the roots of both sides were imaged, so that reproducibility could be assessed within the individual.

## Materials and Methods

### Tissue acquisition and dissection

C7 nerve root specimens were obtained from anatomical body donors within 24 hours of death. Roots were dissected as proximally as surgically accessible from the extraforaminal segment and harvested together with their continuation into the brachial plexus up to the division into anterior and posterior divisions. Specimens were transferred to 4 % paraformaldehyde and immersion-fixed for 24 hours at room temperature.

Twenty-eight specimens came from 12 donors. Seventeen were C7 roots from 10 donors, seven of whom contributed both sides. The other 11 were roots from the neighbouring levels (six C5–C6, five C8–Th1) from seven donors, five of whom also contributed a C7 root. Neighbouring-level roots were dissected, processed and imaged by the same procedure and are used as a comparison group. Age and sex were recorded for 10 of the 12 donors (seven male, three female; median age 80.5 years, range 75–93 years). Recorded causes of death were cardiovascular disease (n = 4), malignancy (n = 2), renal or hepatorenal failure (n = 2) and gastrointestinal haemorrhage (n = 1), for one donor no cause of death was recorded. All donors had donated their bodies during their lifetime to the Center for Anatomy and Cell Biology, Medical University of Vienna, for research and teaching. The study was approved by the Ethics Committee of the Medical University of Vienna (EK No. 1189/2025).

### Sample preparation and contrast staining

Following fixation, specimens were contrast-stained for micro-CT using a modified Lugol-buffered iodine protocol.[9,10] The staining solution was prepared as 150 ml 5 % Lugol’s solution combined with 75 ml 2x Sørensen phosphate buffer and 75 ml distilled water (final iodine concentration 2.5 %). Each specimen was placed in a 50 ml Falcon tube, tubes were agitated on an orbital shaker at 200 rpm and 23 °C. Staining solution was renewed once after 7 days, for a total staining duration of 14 days (two cycles). For scanning, specimens were transferred to a custom 3D-printed sample holder that allowed reproducible positioning within the scanner field of view while preventing tissue movement and dehydration during acquisition. The sample holders were printed in an upright orientation using a Formlabs 3B printer (Formlabs, Somerville, MA, USA) with Clear Resin V4. Slicing was performed using PreForm software with an adaptive layer thickness ranging from 25 µm to 100 µm. After 3D printing, the parts were cleaned in pure isopropyl alcohol. Post-curing was carried out at 50 °C under UV light for 20 min, using Form Cure.

### Micro-CT scanning

Samples were scanned on an XRadia MicroXCT-400 micro-computed tomography system (Carl Zeiss X-ray Microscopy, Pleasanton, CA, USA) using the 0.4x detector assembly at an isotropic voxel size of 11.28 µm. Scans were acquired at a tube voltage of 90 kVp and a tube current of 88 µA using the Zeiss LE#4 source filter, with an exposure time of 5 s per projection (detector binning = 1) and an angular increment of 0.33°. To account for processing-related dimensional changes, specimens were marked with proximal and distal sutures before fixation. The inter-suture distance was measured before staining and on the reconstructed scan.

### Image segmentation and skeletonization

Reconstructed scan volumes were exported as TIFF stacks and converted to HDF5. Fascicular structures were segmented in Ilastik (v1.4)[11] using a binary two-class pixel classifier (“fascicle” vs. “background”) with the full set of 37 available pixel-level features (intensity, edge, and texture descriptors across multiple Gaussian scales). Training was performed iteratively: a first pass on sparsely annotated regions was followed by a refinement pass on misclassified areas to minimize total annotation effort while maximizing boundary fidelity. Segmentation results were exported as 8-bit HDF5 (“Simple Segmentation”; Fig 1). Segmentation masks were imported into Amira/Avizo (Thermo Fisher Scientific; 2020.1) for morphological cleaning and skeletonization, alongside the original grey-scale data with matched voxel spacing and origin. Masks were binarized by arithmetic threshold (a == 255), followed by 3D morphological opening (5-voxel ball element), removal of disconnected components smaller than 10^5 voxels, a 3D median filter (3 iterations, 26-connectivity, ball element), and slice-wise (XY) hole filling (threshold = 1, 8-connectivity). The cleaned binary volume was then skeletonized using Amira’s Distance-Ordered Thinning module (minimum terminal length 35 voxels). Skeleton centrelines were vectorized with the Trace Lines module and smoothed using the Smooth Line Set module (default parameters).

**Fig 1.**
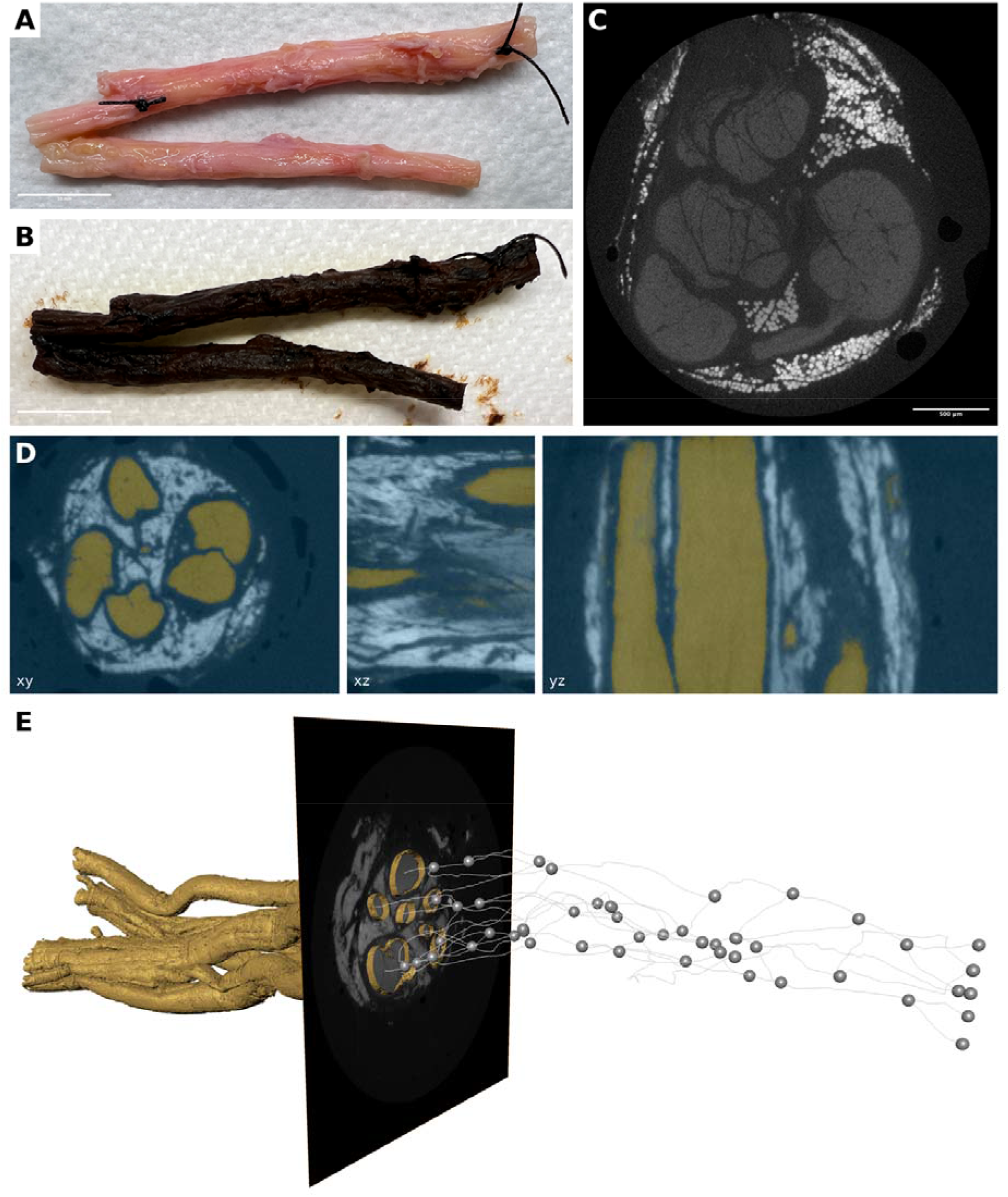
From specimen to directed graph. (a) Nerve-root specimen after harvest and before fixation, with sutures marking the proximal and distal reference points used for the shrinkage correction. (b) The same specimen after 14 days of buffered Lugol’s iodine contrast staining. (c) Transverse micro-CT section of a stained root, fascicles appear as homogeneous grey compartments bounded by perineurium and embedded in epineurial tissue. (d) Fascicle segmentation (gold) by the pixel classifier, overlaid on the grey-scale data (blue colour map) in three orthogonal planes: xy transverse, xz and yz longitudinal. (e) Three-dimensional reconstruction showing segmented fascicular surface (gold), a transverse section with the segmented fascicle contours, and the fascicle centrelines obtained by skeletonization (grey lines).

### Shrinkage correction

A subset of specimens (n = 8) was used to estimate processing-related dimensional changes. Sutures were placed at proximal and distal ends of each specimen, inter-suture distances were measured on native tissue and on scan reconstructions. The proportional difference indicated a mean shrinkage of 24.0% (SD 2.29%). This global proportional correction was applied to all scan-derived axial lengths.

### Graph reconstruction

Skeleton data exported from Amira was parsed in R using the igraph package. Each skeleton was reconstructed as a multigraph with nodes representing branching/endpoint positions and edges representing fascicular segments. Edges were assigned a direction from lower-z to higher-z coordinate, with the axis harmonized to a consistent proximal-to-distal orientation across specimens (Fig 1). Components were selected at two stages: voxel components smaller than 10^5 voxels were removed in Amira before skeletonization, and on the reconstructed graph only the largest connected component was retained, so that a specimen with isolated fragments contributes one continuous network.

### Topological feature computation

For each specimen, a directed multigraph was built in which every reconstructed fascicle segment is one edge. Nodes, edges and connected components were counted, and nodes were classified by degree as sources (in-degree 0), sinks (out-degree 0), branch nodes (out-degree ≥ 2), merge nodes (in-degree ≥ 2), hybrid nodes (both ≥ 2) or pass-through nodes (in-degree = out-degree = 1). Reorganization density was defined as the number of branch and merge events per millimetre z-span, with a hybrid node counted twice, once in each role. Throughout, compartment denotes the perineurium-bounded space that the reconstruction resolves at this voxel size; two fibre groups are called separate only while a perineurial partition lies between them. The density counts events, and a node at which one bundle divides while another pair unites is two events. Table 1 gives the number of unique reorganization nodes, where a hybrid node is counted once. Internodal length was defined as the shrinkage-corrected curved length of an edge, i.e. the distance a strand runs between successive reorganization nodes and is reported as the per-root median. Segments truncated at the axial margins of the imaged volume were retained. The number of parallel strands was measured per root and used to check that the density and internodal-length estimates were consistent. To test for a proximo-distal gradient, branch and merge events were binned along z into six equal bins per root. The Spearman correlation between binned density and bin position was computed per root and the coefficients were tested against zero with a Wilcoxon signed-rank test.

**Table 1.**
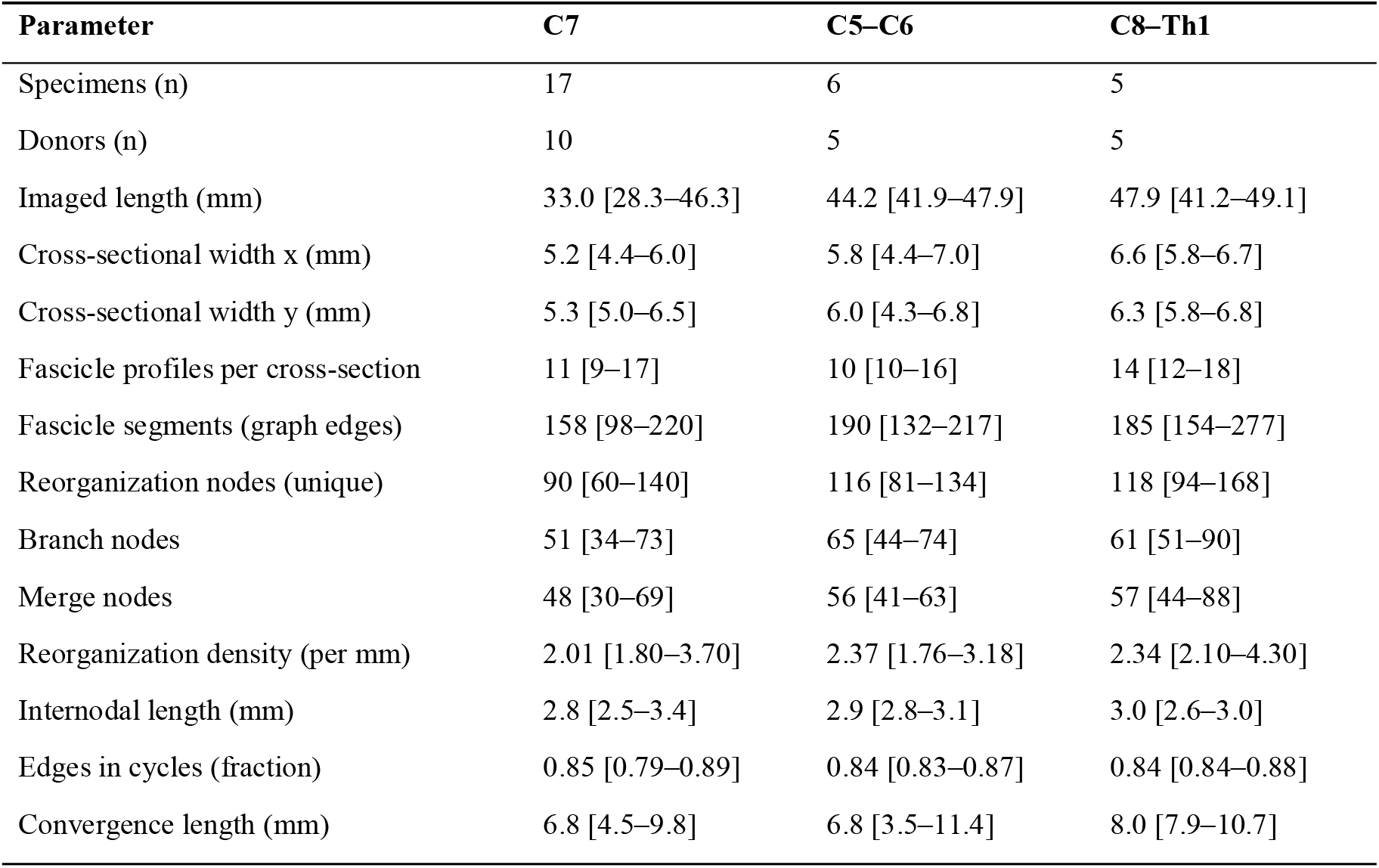
Anatomical and graph-topological parameters of the human cervical nerve root. Median [interquartile range] per specimen, for the 17 C7 roots and the neighbouring C5–C6 (n = 6) and C8–Th1 (n = 5) roots. Axial lengths are shrinkage-corrected (x1.316); cross-sectional widths are not. Reorganization nodes are unique nodes at which fascicles branch or merge. Fascicle profiles per cross-section: median number of fascicle segments intersecting a transverse plane, sampled at 1 mm intervals. Edges in cycles: fraction of segments belonging to a closed loop.

| **Parameter** | **C7** | **C5–C6** | **C8–Th1** |
|---|---|---|---|
| Specimens (n) | 17 | 6 | 5 |
| Donors (n) | 10 | 5 | 5 |
| Imaged length (mm) | 33.0 [28.3–46.3] | 44.2 [41.9–47.9] | 47.9 [41.2–49.1] |
| Cross-sectional width x (mm) | 5.2 [4.4–6.0] | 5.8 [4.4–7.0] | 6.6 [5.8–6.7] |
| Cross-sectional width y (mm) | 5.3 [5.0–6.5] | 6.0 [4.3–6.8] | 6.3 [5.8–6.8] |
| Fascicle profiles per cross-section | 11 [9–17] | 10 [10–16] | 14 [12–18] |
| Fascicle segments (graph edges) | 158 [98–220] | 190 [132–217] | 185 [154–277] |
| Reorganization nodes (unique) | 90 [60–140] | 116 [81–134] | 118 [94–168] |
| Branch nodes | 51 [34–73] | 65 [44–74] | 61 [51–90] |
| Merge nodes | 48 [30–69] | 56 [41–63] | 57 [44–88] |
| Reorganization density (per mm) | 2.01 [1.80–3.70] | 2.37 [1.76–3.18] | 2.34 [2.10–4.30] |
| Internodal length (mm) | 2.8 [2.5–3.4] | 2.9 [2.8–3.1] | 3.0 [2.6–3.0] |
| Edges in cycles (fraction) | 0.85 [0.79–0.89] | 0.84 [0.83–0.87] | 0.84 [0.84–0.88] |
| Convergence length (mm) | 6.8 [4.5–9.8] | 6.8 [3.5–11.4] | 8.0 [7.9–10.7] |

### Origin labels and convergence length

Each source node (in-degree 0) was given a unique origin label. Labels were propagated downstream in topological order so that every node carries the union of its parents’ labels. Labels are never re-separated: once two groups have merged, every downstream segment carries both labels, including both daughters of a later division, and the two groups are counted as sharing a compartment from that point on. A strand that first appears distal to the cut plane is a source in its own right and receives a new label. For each pair of origins, the convergence length is the distance from the more distal origin to the first node whose label set contains both. Per root, the median over converging pairs is reported together with the converging fraction and, because non-converging pairs are right-censored at the end of the imaged segment, a Kaplan–Meier median. Convergence length and the half-retention distance defined below are both half-loss distances; they differ only in the reference point, a group’s origin for the former and a second transverse plane for the latter. A root that resolves as a single proximal trunk has no separable origin pairs and was excluded from the pairwise analyses.

### Matched comparison of compartment topology and spatial arrangement

Compartment topology and spatial arrangement were tracked for labelled fascicle groups between pairs of transverse planes, spaced 1 mm apart. Retention of compartment topology is the probability that two groups in separate compartments at the proximal plane are still separate at the distal plane; two groups share a compartment if a single segment crossing the plane carries both labels. Retention of spatial arrangement is Kendall’s τ between a group’s distances to all other groups at the two planes, averaged over groups. The half-retention distance is the plane separation at which a measure crosses 50 % retention. Spatial arrangement was additionally scored categorically, as membership in one of four quadrants centred on the centroid of the fascicle profiles.

### Statistical analysis

Sample-level features are reported as median and interquartile range (IQR) unless stated otherwise. Left–right concordance in the seven paired donors was quantified with the one-way random-effects intraclass correlation coefficient (ICC), with 95 % confidence intervals. Paired comparisons used Wilcoxon signed-rank tests. Because a near-zero ICC can reflect either non-concordance or an unreliable measure, each metric was referred to its own split-half reliability ceiling (Spearman–Brown corrected). Differences across cervical levels were assessed with Kruskal–Wallis tests and ε^2^ effect sizes. Subgroup comparisons used Wilcoxon rank-sum tests, and all rank correlations are Spearman’s ρ. Analyses were performed in R 4.5.

## Results

### The human C7 root is a dense, continuously reorganizing network

Micro-CT imaging and directed-graph reconstruction succeeded for all 28 spinal nerve-root specimens (Fig 1): 17 C7 roots from 10 donors (seven paired left/right, three single-side), with 6 C5–C6 and 5 C8–Th1 roots from overlapping donors as a comparative axis. Imaged z-spans of the C7 roots after shrinkage correction had a median of 33.0 mm (range 20.8 to 91.7 mm; median 41.3 mm across all 28 specimens; Table 1).

A median of 11 fascicle cross-sections were present at any given plane of a C7 root (IQR 9– 17, range 7–24). Counting every branch and merge event across all fascicles gives a reorganization density of 2.0 events per mm of root (IQR 1.8–3.7, per-root range 0.7–6.5; Fig 2). A second, per-strand measure of the same property, the internodal length a fascicle runs between successive reorganization points, had a median of 2.8 mm (per-root medians 1.6–5.3 mm; Table 1) and was shorter in roots with a denser network (ρ = −0.82). Fascicular compartments are thus subdivided and reconstituted every few millimetres along the imaged root. Individual axons are continuous, so this reorganization redistributes fibres among perineurial compartments instead of splitting or fusing the fibres themselves. One C5–C6 root resolved into a single proximal trunk and was excluded from the pairwise analyses (n = 27).

**Fig 2.**
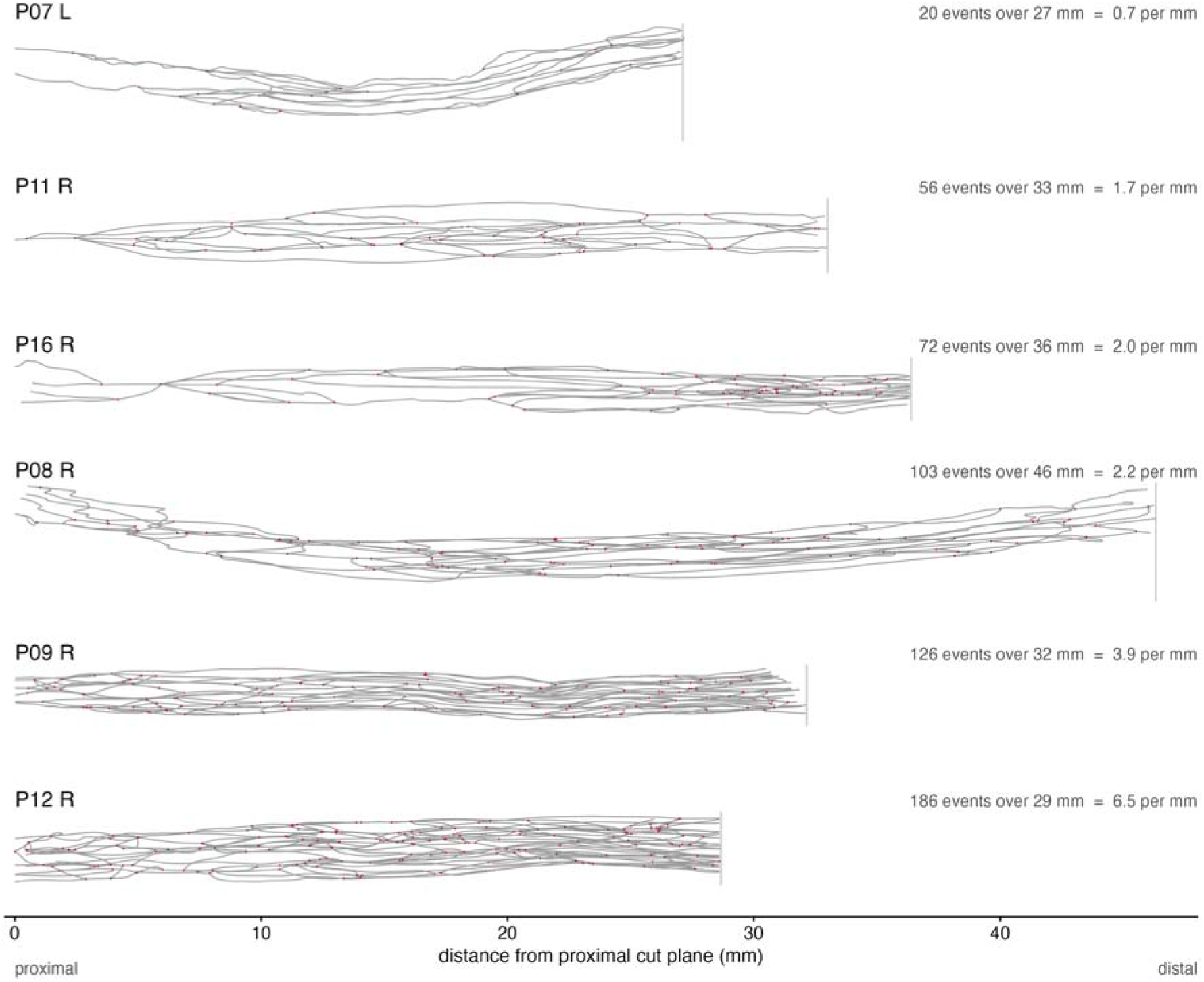
The human C7 root is a dense, continuously reorganizing network. Fascicle centrelines of six of the 17 C7 roots, ordered by reorganization density (cohort median 2.0 events per mm). Grey: centrelines, projected onto one cross-sectional axis, which is compressed 2x relative to the axial axis. Red: nodes at which fascicles branch or merge. Labels give the donor and side (left) and the event count, imaged length and density of that root (right).

### Fascicular reorganization is individually characteristic in rate but not in location

In the seven donors imaged as left/right pairs, a donor’s two sides agreed closely on the rate of reorganization: ICC = 0.95 [95 % CI 0.14–0.99] for reorganization density (Fig 3a) and 0.86 [0.50–0.97] for internodal length (Fig 3b). They did not agree on its location. As the location measure we used the convergence length, the axial distance from the origin of two fascicle groups to the point at which they first share a compartment (ICC = −0.20 [−0.78–0.57]; Fig 3c). The density ICC exceeded the convergence-length ICC by 1.15 (95 % CI 0.09–1.70, p = 0.020). Neither pattern changed when any single donor was left out (Table S1). Density and internodal length essentially reached their own split-half reliability ceilings, whereas convergence length fell far below its ceiling of 0.77 (Fig 3a–c, lower strips). No systematic left–right bias was present for any metric (paired Wilcoxon, smallest p = 0.11). Within the limits of this sample, the rate of reorganization along the root therefore appears donor-specific and mirrored between sides, whereas the axial position at which a given fascicle group reorganizes does not.

**Fig 3.**
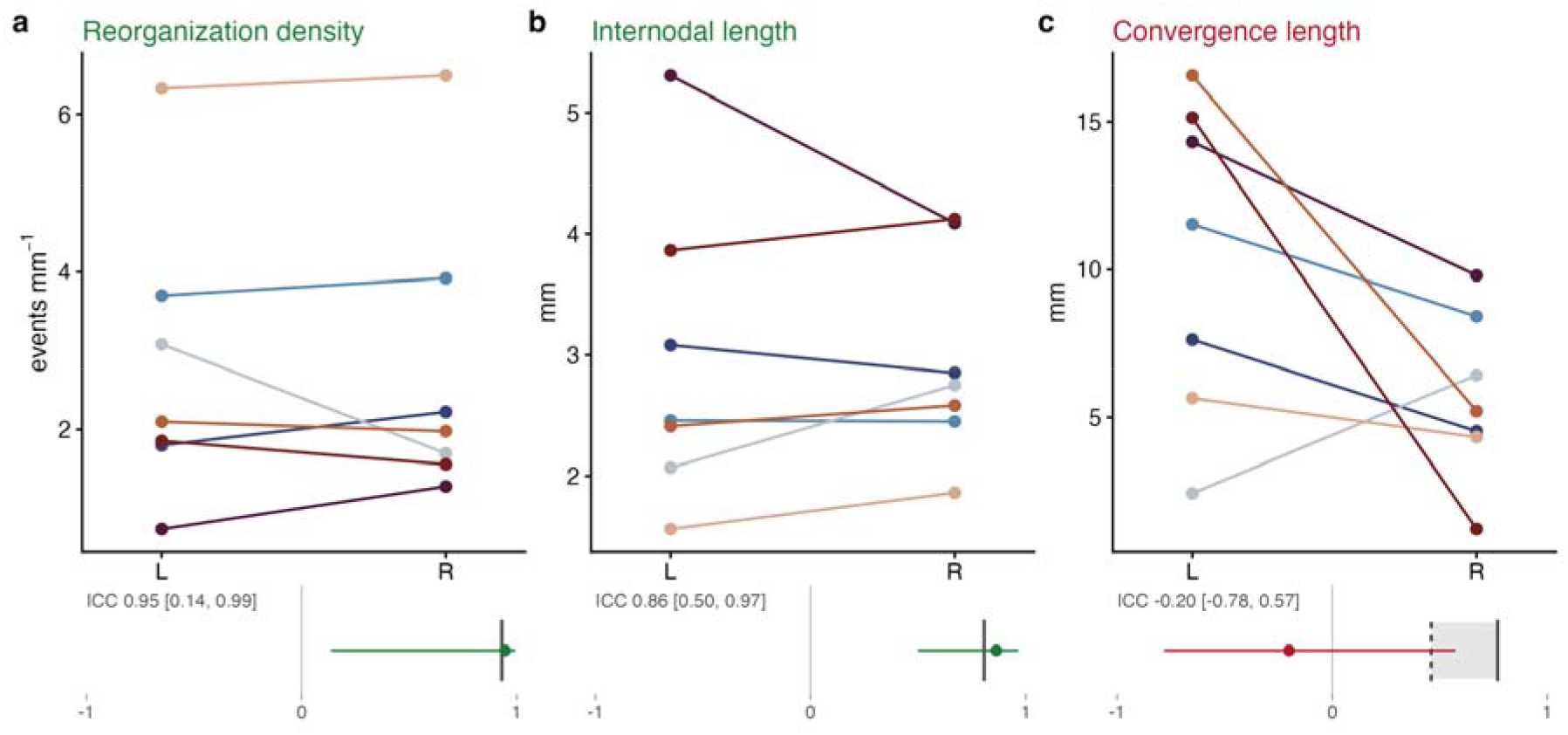
Reorganization rate is an individual trait, its axial placement is not. (a–c) Paired left versus right values, one line per donor, for the seven donors imaged as left/right C7 pairs: (a) reorganization density, (b) per-root median internodal length, (c) per-root median convergence length. Beneath each panel, on a common −1 to 1 axis, the left–right ICC(1,1) with its 95 % bootstrap confidence interval and that measure’s own split-half reliability ceiling (dark tick, Spearman–Brown corrected). Convergence length falls far below both of its ceilings, drawn as a band from 0.46 to 0.77 (pair split; solid tick). Grey vertical line: ICC = 0. ΔICC (density minus convergence length) = 1.15 [0.09, 1.70], p = 0.020.

### Compartment topology decays faster than spatial arrangement

When labelled groups were tracked along the root from their origins, the fraction of initially separate pairs still in separate compartments fell steeply within the first few millimetres. The convergence length had a median of 6.8 mm (IQR 4.5–9.8 mm; Kaplan–Meier median also 6.8 mm; per-root medians 1.2–16.6 mm), and nearly all pairs converged within the imaged segment (median 100 %, minimum 70 % per root). Convergence length was unrelated to the number of proximal origins (ρ = −0.03, p = 0.90) or to imaged root length (ρ = 0.07, p = 0.78), pointing to a tissue property rather than a field-of-view effect (Fig 4a). Fig 4b shows one long C7 root whose groups enter as spatially distinct origins and progressively intermix distally; Fig 4c shows the matching decline in the fraction of its cross-sections that trace back to a single origin.

**Fig 4.**
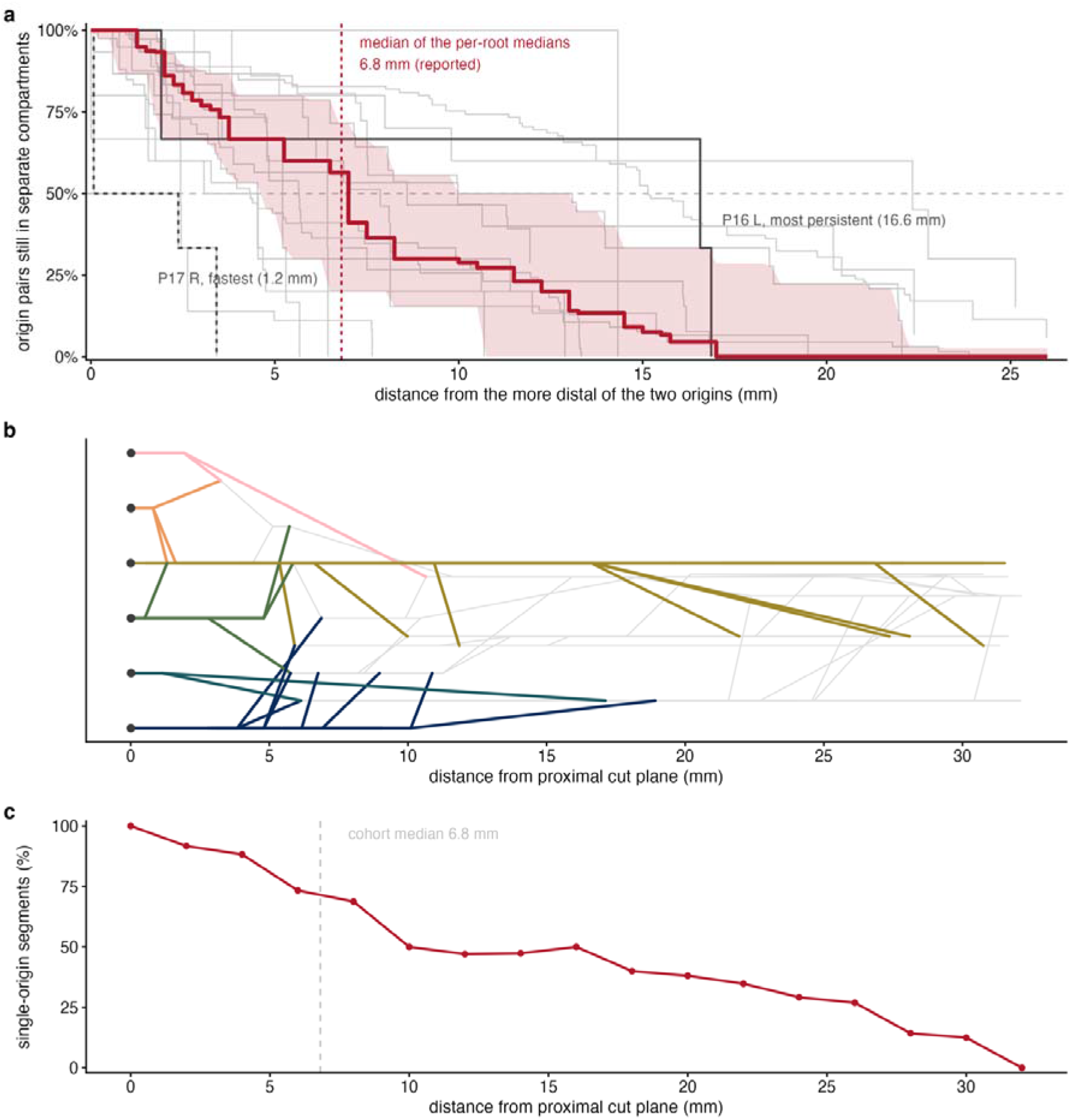
Fascicle groups converge within millimetres of their origin. (a) Two fascicle groups lose their separation within millimetres. Kaplan–Meier curves for the fraction of origin pairs still in separate compartments, against distance from the more distal of the two origins. Pairs not yet pooled at the end of the imaged segment enter right-censored. Red: pointwise median over the 17 C7 roots with the interquartile band. Grey: one curve per root, with the fastest (P17 R) and the most persistent (P16 L) labelled. Dashed horizontal line: half of the pairs merged. Dotted vertical line: 6.8 mm, the median of the per-root medians (per-root range 1.2– 16.6 mm). (b) In one root (P09 R), all six origins share a compartment with another within 6.1 mm. Each origin has its own colour, a segment is coloured while it still traces back to exactly one origin and grey once it pools more than one. Vertical position orders the origins medio-laterally at the cut plane, and lines run straight between nodes. (c) Single-origin cross-sections fall away over the length of the root: fraction of the segments crossing each plane whose proximal node still traces to exactly one origin, same root. Dashed vertical line: cohort median convergence length, 6.8 mm.

Because the convergence length is measured from a group’s origin, it does not show how far a relationship found at an arbitrary level remains valid. We therefore compared compartment topology and spatial arrangement in the same groups at the same pairs of transverse planes (15 of 17 C7 roots). Compartment topology fell below 50 % retention at a plane separation of 3.8 mm. Spatial arrangement was far more stable: at 8 mm, the largest separation over which both could be measured, 88 % of neighbour orderings were retained, whereas only 25 % of pairs still occupied separate compartments (Fig 5a). After correction for chance agreement, compartment topology decayed 3.0-fold faster than spatial arrangement (95 % CI 2.1–4.7; Fig 5b). Sensitivity analyses and a categorical four-quadrant score of spatial arrangement gave the same direction of effect. Fascicle groups therefore exchange perineurial compartments while largely holding their positions relative to one another.

**Fig 5.**
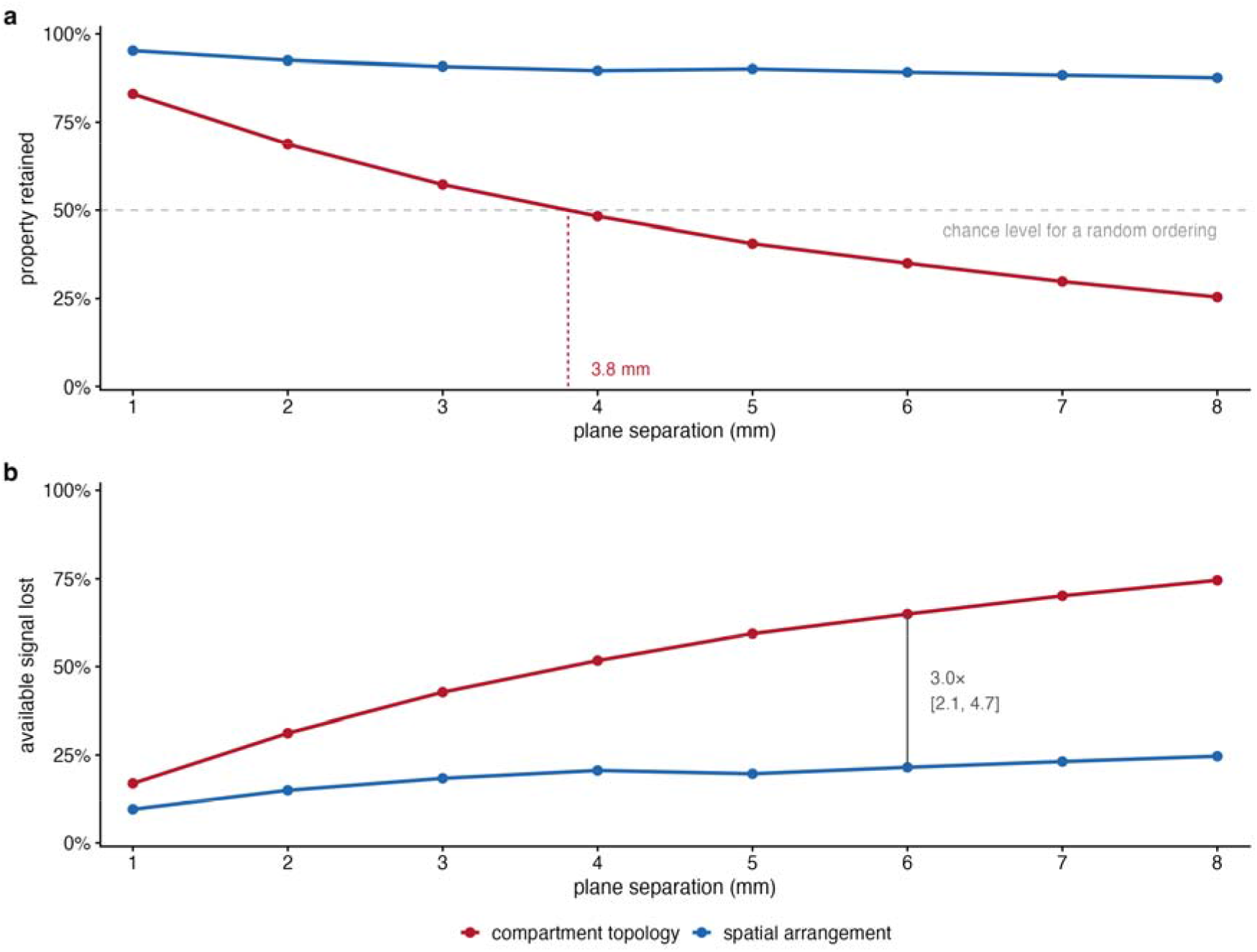
Compartment topology decays faster than spatial arrangement. Both properties are evaluated on the same fascicle groups at the same plane pairs, in the 15 of 17 C7 roots with evaluable pairs. (a) Retention against plane separation: the probability that a pair still occupies distinct compartments (compartment topology, red) and that a neighbour ordering is preserved (spatial arrangement, blue). At 8 mm, 88 % of orderings and 25 % of separate compartments survive. Dotted vertical line: 3.8 mm, the matched half-retention distance of compartment topology, spatial arrangement does not reach half retention within the 8 mm over which both could be measured. (b) The same data as the fraction of available signal lost, that is of the span from each measure’s own chance level to perfect retention. Bracket: ratio of the two losses at 6 mm, 3.0 [2.1, 4.7].

### Generality across cervical levels

Reorganization density and convergence length showed no detectable difference between C7 and the neighbouring cervical levels (Kruskal–Wallis p = 0.57 and 0.64; ε² ≤ 0.05; Fig S1). Within the imaged extraforaminal segment, reorganization density increased distally (per-root Spearman ρ against normalized position, median +0.41, rising in 13 of 17 roots; Wilcoxon signed-rank p = 0.029).

Because micro-CT geometry cannot distinguish afferent from efferent fibres, the direction in which fascicle groups appear to merge follows the imaging orientation. The individuality dissociation is invariant to this choice (structural concordances remain high and convergence placement non-concordant under either orientation), whereas the merging-versus-separating reading is not, and is treated accordingly.

## Discussion

Somatotopic organization within the C7 nerve root has largely been presumed rather than measured along its course. Continuous three-dimensional tracking qualifies that assumption in two ways. First, the rate at which a root reorganizes is characteristic of the individual and mirrored between sides, whereas the locations at which it does so are not. Second, the two readouts of fascicular identity persist over different distances: on matched groups at matched pairs of planes, compartment topology falls below half retention within 3.8 mm, whereas spatial arrangement is still above half retention at 8 mm.

To our knowledge, the only other human nerve in which fascicular split and merge events have been quantified from continuous micro-CT is the cervical vagus, where Upadhye and colleagues report a fascicle split or merge every ∼560 µm[1]. Our rate of 2.0 events per millimetre, one event every 500 µm, is closely similar, in a different nerve and with an independently developed imaging and analysis pipeline. Sunderland’s classical reconstructions of the limb nerves describe the same behaviour qualitatively, with funicular patterns that remain constant over only short lengths of nerve[6]. Together, these observations suggest that frequent fascicular reorganization is not unique to the cervical root but may be a general feature of human peripheral nerve architecture.

The frequency of fascicular reorganization and the location at which it occurs differ in their reproducibility. The reorganization rate appears to be a reproducible individual trait: it agrees closely between the two roots of the same donor. In contrast, the location at which a particular fascicle group converges is not reproducible between sides, even within the same individual. That a reproducible generative rule can produce a non-reproducible realization is established in developmental neurobiology[12]. We measure that distinction in a human peripheral nerve and locate it in the fascicular plexus. A population-average or contralateral "fascicle atlas" cannot specify where a given individual’s fascicles will be, because that placement is not shared even between one person’s own two roots. The one systematic map of the root’s fascicular topography states that it could not address anatomical variation from one plexus to another, because its sample was small and its areas were manual estimates[13]. The paired design used here addresses that question within donors. Laterality and inter-individual heterogeneity of human fascicular organization have been reported in the vagus, where they are proposed to contribute to the variable response to stimulation[14], our result supplies a reason such heterogeneity should be expected.

Every technique that operates on part of a root selects that part by position, and the distances measured here limit how far along the root a position identifies the same fascicles. Contralateral C7 transfer reroutes one C7 root to reinnervate the opposite limb[15], its hemi-C7 variants harvest only part of the root[16], and the separable length of C7 has been measured for this purpose[8]. The same limit applies to the reconstruction of any plexus root across a defect, even one that can be bridged without tension. Once the resected length exceeds about 4 mm, fewer than half of the initially separate fascicle groups still lie in separate compartments at the two stumps (half retention at 3.8 mm; 25 % at 8 mm), so that fascicle-to-fascicle matching loses its anatomical basis. The relative arrangement of the groups, in contrast, is largely preserved over at least 8 mm, which suggests that maintaining the rotational alignment of the stumps remains meaningful over that distance. Models used to design selective stimulation are built on fascicular geometry segmented from individual specimens[17], and predicted thresholds are already known to be sensitive to anatomical variation between subjects[18]. Our data add that the layout does not transfer even between one donor’s own two sides, although the rate of its reorganization does. A map, whether from an atlas or from the contralateral side, is therefore unlikely to locate a given individual’s fascicles, and targets would have to be identified functionally.

The prevailing model treats peripheral-nerve organization as somatotopic, with fibre groups to a common target holding consistent territories over usable lengths in the distal nerve[2,3]. At the root and plexus level that assumption has been carried over from the distal nerve without being tested. Prior evidence comes from microdissection at the root[7,13] and serial sectioning in the limb nerves[4,6], which register differences between levels or follow single bundles by hand but do not quantify how fast an identified relationship decays along the root. Continuous measurement in the root shows identity decaying within millimetres, whereas distal fascicle groups hold position over far longer distances. A half-retention distance is therefore probably not a single number for a nerve, but a profile that lengthens distally. Fascicular organization in the median nerve settles over a short segment distal to the epicondyles and then remains essentially unaltered[19], yet in the one direct comparison available, coarser modalities resolved only about half of the interfascicular connections seen by magnetic resonance microscopy in the same specimens[20]. Clinically, distal fascicular organization is stable over any length an operative field spans. Distal values obtained by interval methods should be read as upper bounds until the same continuous measurement is applied along the length of a nerve.

## Limitations

Specimens were harvested outside the intervertebral foramen and never captured the foraminal or intradural segments, so the half-retention distances described apply to the proximal extraforaminal root. Micro-CT geometry cannot distinguish afferent from efferent fibres, so the direction in which fascicle groups appear to merge follows the imaging orientation alone. At 11 µm the reconstruction resolves perineurial compartments rather than axons, so fascicular somatotopy is a surrogate for fibre-level organization, and the claim that branching redistributes continuous fibres among compartments follows from established fibre anatomy rather than from direct observation here. Origin labels are never re-separated after a merge, so a merge followed by a division is treated as complete mixing, although fibres may cross a shared compartment without intermingling. The distances reported for compartment topology are therefore lower bounds on the distance over which fibre groups remain segregated. Fascicle calibre was excluded by design, so all fascicles enter the length measures with equal weight, size weighting is a natural refinement but would apply equally to both sides of a donor and is unlikely to alter the dissociation. The shrinkage correction is a single global scalar (24.0 %, SD 2.29 %).

## Conclusion

Continuous three-dimensional tracking shows that the internal architecture of the human C7 nerve root is characteristic of the individual and consistent between sides, whereas the locations of reorganization are not. In the proximal root, fascicle groups merge within a few millimetres but largely keep their position relative to one another over at least 8 mm. A group’s position in the cross-section therefore remains informative after its fascicle has merged with others, but it cannot be pre-specified from an atlas or the contralateral side and has to be identified in the individual root.

## Acknowledgments

This research was supported using resources of the VetCore Facility (Imaging) of the University of Veterinary Medicine Vienna. The authors further acknowledge Erik Kornfellner (Medical University of Vienna; UAS Technikum Vienna) and Martin Schmoll (Center for Medical Physics and Biomedical Engineering, Medical University of Vienna) for the fabrication of the custom 3D-printed sample holder.

## Ethics approval

All donors had donated their bodies during their lifetime to the Center for Anatomy and Cell Biology, Medical University of Vienna, for research and teaching. The study was approved by the Ethics Committee of the Medical University of Vienna (EK No. 1189/2025).

## Data availability statement

The data that support the findings of this study are openly available at the following DOI: 10.5281/zenodo.23951706. The deposit contains the fascicular skeleton exports of all 28 roots and the analysis code. The raw micro-CT volumes (approximately 45 GB) are available from the corresponding author upon reasonable request.

## References

[1] Upadhye A R, Kolluru C, Druschel L, Al Lababidi L, Ahmad S S, Menendez D M, Buyukcelik O N, Settell M L, Blanz S L, Jenkins M W, Wilson D L, Zhang J, Tatsuoka C, Grill W M, Pelot N A, Ludwig K A, Gustafson K J and Shoffstall A J 2022 Fascicles split or merge every ∼560 microns within the human cervical vagus nerve *J*. Neural Eng. 19 054001

[2] Bäumer P, Weiler M, Bendszus M and Pham M 2015 Somatotopic fascicular organization of the human sciatic nerve demonstrated by MR neurography Neurology 84 1782–7

[3] Stewart J D 2003 Peripheral nerve fascicles: Anatomy and clinical relevance Muscle and Nerve 28 525–41

[4] Jabaley M E, Wallace W H and Heckler F R 1980 Internal topography of major nerves of the forearm and hand: A current view The Journal of Hand Surgery 5 1–18

[5] McKinley J C 1921 THE INTRANEURAL PLEXUS OF FASCICULI AND FIBERS IN THE SCIATIC NERVE Arch NeurPsych 6 377

[6] Sunderland S 1945 The intraneural topography of the radial, median and ulnar nerves Brain 68 243–99

[7] Yokoyama I 1989 [Study on the intraneural topography of the brachial plexus] Nihon Seikeigeka Gakkai Zasshi 63 1085–102

[8] Qin B, Fu G, Yang J, Wang H, Zhu Q, Liu X, Zhu J and Gu L 2015 Microanatomy of the Separable Length of the C7 J reconstr Microsurg 32 109–13

[9] Degenhardt K, Wright A C, Horng D, Padmanabhan A and Epstein J A 2010 Rapid 3D Phenotyping of Cardiovascular Development in Mouse Embryos by Micro-CT With Iodine Staining Circ: Cardiovascular Imaging 3 314–22

[10] Pauwels E, Van Loo D, Cornillie P, Brabant L and Van Hoorebeke L 2013 An exploratory study of contrast agents for soft tissue visualization by means of high resolution X-ray computed tomography imaging Journal of Microscopy 250 21–31

[11] Berg S, Kutra D, Kroeger T, Straehle C N, Kausler B X, Haubold C, Schiegg M, Ales J, Beier T, Rudy M, Eren K, Cervantes J I, Xu B, Beuttenmueller F, Wolny A, Zhang C, Koethe U, Hamprecht F A and Kreshuk A 2019 ilastik: interactive machine learning for (bio)image analysis Nat Methods 16 1226–32

[12] Mitchell K J 2024 Variability in Neural Circuit Formation Cold Spring Harb Perspect Biol 16 a041504

[13] Sinha S, Prasad G L and Lalwani S 2016 A cadaveric microanatomical study of the fascicular topography of the brachial plexus JNS 125 355–62

[14] Biscola N P, Bartmeyer P M, Beshay Y, Stern E, Mihaylov P V, Powley T L, Ward M P and Havton L A 2024 Laterality, sexual dimorphism, and human vagal projectome heterogeneity shape neuromodulation to vagus nerve stimulation Commun Biol 7 1536

[15] Zheng M-X, Hua X-Y, Feng J-T, Li T, Lu Y-C, Shen Y-D, Cao X-H, Zhao N-Q, Lyu J-Y, Xu J-G, Gu Y-D and Xu W-D 2018 Trial of Contralateral Seventh Cervical Nerve Transfer for Spastic Arm Paralysis N Engl J Med 378 22–34

[16] Songcharoen P, Wongtrakul S, Mahaisavariya B and Spinner R J 2001 Hemi-contralateral C7 transfer to median nerve in the treatment of root avulsion brachial plexus injury The Journal of Hand Surgery 26 1058–64

[17] Musselman E D, Cariello J E, Grill W M and Pelot N A 2021 ASCENT (Automated Simulations to Characterize Electrical Nerve Thresholds): A pipeline for sample-specific computational modeling of electrical stimulation of peripheral nerves ed D Schneidman-Duhovny PLoS Comput Biol 17 e1009285

[18] Mishra L N, Kulkarni G and Gadgil M 2022 Modeling the Impact of the Variation in Peripheral Nerve Anatomy on Stimulation JPR **Volume** 15 4097–111

[19] Delgado-Martínez I, Badia J, Pascual-Font A, Rodríguez-Baeza A and Navarro X 2016 Fascicular Topography of the Human Median Nerve for Neuroprosthetic Surgery *Front*. Neurosci. 10

[20] Pušnik L, Lechner L, Serša I, Cvetko E, Haas P, Jengojan S A and Snoj Ž 2024 3D fascicular reconstruction of median and ulnar nerve: initial experience and comparison between high-resolution ultrasound and MR microscopy Eur Radiol Exp 8 100

