## supplementary information for "Bilateral analysis of the fascicular architecture of the human C7 nerve root: consistent rates but variable locations of reorganization"


Data and code: https://doi.org/10.5281/zenodo.23951706

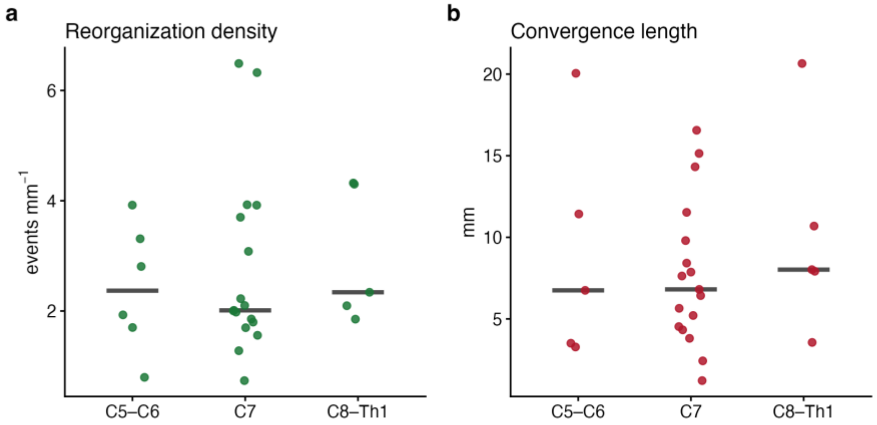


Fig S1. Fascicular architecture at C7 does not differ detectably from the neighbouring levels. All roots of the cohort, grouped by spinal level: C5–C6 ($n = 6$), C7 ($n = 17$), C8–Th1 ($n = 5$). (a) Reorganization density, branch plus merge events per mm of shrinkage-corrected root length; Kruskal–Wallis $H = 1.14$, $df = 2$, $p = 0.57$, $\varepsilon^2 = 0.04$ ($n = 28$). (b) Per-root median convergence length; $H = 0.88$, $df = 2$, $p = 0.64$, $\varepsilon^2 = 0.03$ ($n = 27$). Points are individual roots, horizontal crossbars the level medians.

Table S1. Left–right concordance of the three metrics in the seven donors imaged as left/right C7 pairs.

| **Metric** | **ICC(1,1)** | **95 % CI** | **Leave-one-out range** | **Wilcoxon p** |
| --- | --- | --- | --- | --- |
| *Reorganization density (per mm)* | 0.95 | 0.14 to 0.99 | 0.78 to 0.99 | 0.813 |
| *Internodal length (mm)* | 0.86 | 0.50 to 0.97 | 0.83 to 0.90 | 0.688 |
| *Convergence length (mm)* | -0.20 | -0.78 to 0.57 | -0.35 to 0.17 | 0.109 |

ICC(1,1), one-way random effects, between a donor's left and right root. 95 % CI from 10 000 bootstrap resamples over donors ($n = 7$ pairs). Leave-one-out range: range of the ICC when each single donor is left out in turn; neither the concordance of density and internodal length nor the absent concordance of convergence length depends on any one donor. Wilcoxon p: paired Wilcoxon signed-rank test of left versus right values.
